# Do Natural PETases Exist: A Spatial Investigation of Amino Acids in Natural PET-Hydrolyzing Enzymes

**DOI:** 10.64898/2026.12.11.773236

**Authors:** Jacob Koch, Evamaria I. Petersen, Peter Fojan

## Abstract

Increased interest in depolymerization of synthetic polymers under mild conditions has spurred the search for enzymes in nature. Today the most prominent group of enzymes with activity against polyethylene terephthalate (PET) is the group of so-called PETases, a subgroup of the serine hydrolase family. An in-depth analysis of the three-dimensional amino acid composition around the active site identified a distinct fingerprint pattern that separates PET-hydrolyzing enzymes from non-PET hydrolyzing serine hydrolases. The quantitative spatial analysis revealed that the solvent accessibility pattern of the amino acids can be used to differentiate between high-, low-performing PET-hydrolyzing enzymes, cutinases, and a representative group of non-PET hydrolyzing serine hydrolases. Surprisingly, threonine was more abundant and solvent exposed in high-activity PET hydrolyzing enzymes as compared to the low-activity PET-hydrolyzing enzymes, suggesting an important role in the interaction of the protein with the PET substrate leading to efficient catalysis. Amino acid neighbor preference analysis showed a higher complexity pattern in PET-hydrolyzing enzymes than observed for the non-PET hydrolyzing serine hydrolases. These results provide a deeper insight into the function of PET-hydrolyzing enzymes, providing novel design criteria to engineer improved variants of PET-hydrolyzing enzymes. This analysis of the amino acid composition around the active site suggests that PETases should rather be considered as cutinases with PET-hydrolyzing activity.

**Graphical Abstract:** 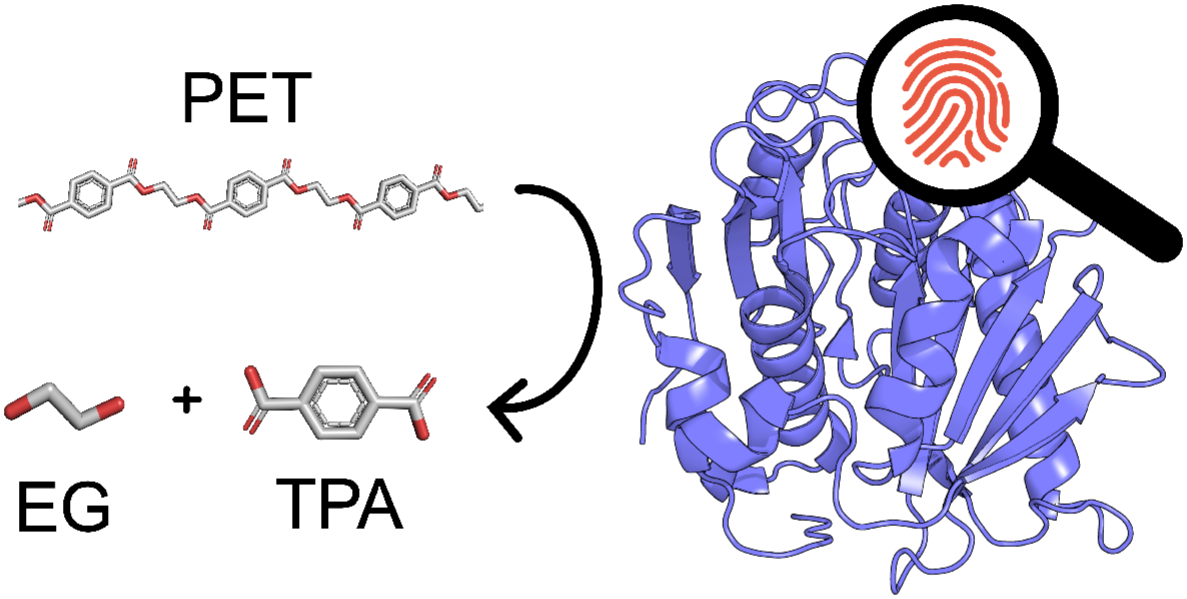

## Introduction

The first enzyme ever shown to hydrolyze PET was the *Thermobifida fusca* cutinase [1]. In the two decades since the discovery, a number of natural PET-hydrolyzing enzymes have been found, where the current golden standard of natural PET-hydrolyzing enzymes is IsPETase from *Ideonella sakaiensis*. This enzyme introduced the new enzyme classification (EC) number 3.1.1.101, which is a classification which encompasses PETases [2]. Cutinases and PETases share a range of features such as the Ser-His-Asp/Glu catalytic mechanism and α/β-fold architecture in addition to high sequence identity and high structural identity with each other [3, 4]. Historically, the first PETases described in literature were originally annotated cutinases (EC 3.1.1.74) and were later on found to be capable of hydrolyzing PET surfaces. From this capability, these enzymes also gained the enzyme classification of PETases (EC 3.1.1.101) upon its establishment [1, 4, 5]. Nowadays, newly characterized PET-hydrolyzing enzymes are assigned to the PETase EC number alone. This prompts the question if PETases constitutes a real distinct enzyme class or are merely a specialized subset of of cutinases. This is especially intriguing given that PET has only been mass produced for about 70 years, a span so short that in evolutionary terms it is unlikely that natural PETases have emerged [6].

Most enzymes act on small, soluble substrates that are partially or completely enveloped within a well-defined active site pocket, such that binding and catalysis are governed by the physicochemical properties of the immediate surrounding environment. In contrast, cutinases and other PET-hydrolyzing enzymes hydrolyze solid, water-insoluble polyester substrates, where the dimensions of a single substrate significantly exceed those of the enzyme and substrate can therefore not be completely contained within the active site [7, 8]. As a result, hydrolysis of the ester bond occurs at the protein-substrate interface, where the surface surrounding the active site plays an important role [9]. Currently, all analyses of PET-hydrolyzing enzymes is either based on sequence alignment or qualitative comparative analyses [10–13]. Here we introduce a quantitative analysis to spatially analyze the physicochemical features and amino acid composition of the active site and the surrounding surfaces of PET-hydrolyzing enzymes with various levels of activity, to gain insight into physicochemical features required to facilitate hydrolysis of PET surfaces.

## Methods

### Dataset Curation

The PETase Activity Natural Dataset (PANDA) was separated into low- and high activity enzyme groups [14]. Entries lacking protein identifiers or sequences, reaction time, or enzyme concentration were excluded. To ensure statistical reliability measurement methods occuring less than 9 times were also excluded. The published activities of all enzymes, for each assay, were standardized through:

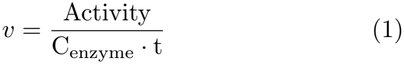

Where C_enzyme_ is the enzyme concentration in µM, t is the reaction time in hours, and activity being expressed in either µM aromatic products, mg/L aromatic products or µg aromatic product per mg PET. The dataset was divided into two groups, depending on whether the assays were being carried out with film or powder material. If the activity exhibited a gaussian distribution, Q1 and Q3 quartiles were used to divide the data into low-activity and high-activity PET hydrolyzing enzymes, whereas if they exhibited a bimodal distribution, it was annotated manually (see supporting information S1). Enzymes with solved crystal structures was obtained from the RCSB PDB database, otherwise their structures were predicted using Boltz-2 with multiple sequence alignment (MSA) [15, 16]. N-terminal signal peptides were identified in the predicted structures as stretches of at least 10 consecutive amino acids with a predicted Local Distance Difference Test (pLDDT) below 90, and were removed following manual inspection. Incomplete sequenced protein sequences, as well as enzymes containing a lid domain were excluded because the active sites alternate between a closed inactive state and an open active state, and lid opening substantially alters the physicochemical environment of the active site. Two reference datasets were used i) A serine hydrolase dataset excluding lipases (EC 3.1.1.3), cutinases (EC 3.1.1.74), and PETases (EC 3.1.1.101) from RCSB PDB. ii) A dataset only containing cutinases (EC 3.1.1.74) from RCSB PDB. The datasets were clustered with MMSeqs2, where the serine hydrolase dataset were clustered with a sequence identity of 30% and sequence coverage of 80% to obtain a representative population, whereas the remaining datasets were clustered using a sequence identity of 95% and sequence coverage of 80% to ensure exclusion of point mutations in the same enzymes [17]. However, for the neighbor analysis a combined dataset of all active PET-hydrolyzing dataset from PANDAS were used to ensure sufficient coverage of the data space.

### Shell and Solvent Accessibility Analysis of Protein Structures

The catalytic Ser–His–Asp/Glu triad was identified using the distances and angles between Ser-O^γ^· · · His-N^ϵ2^ and His-N^δ1^· · · carboxylate O (Asp-O^δ1^/O^δ2^ or Glu-O^ϵ1^/O^ϵ2^) depending on which atom pair is closest. A triad was accepted when atom pairs were within hydrogen bonding distance (1.5 Å to 4 Å) and the three atoms formed a spatial arrangement in which the serine-acid separation was the longest separation distance of the Ser-Oγ· · · His–N^ϵ2^· · · Carboxylate-O. The angle of acceptance, at His–N^ϵ2^, was between 1.9 and 3.1 radians. Around the identified nucleophilic serine, surrounding amino acids were grouped into concentric radial shells of a fixed 2 Å width of relevant sidechain atoms, where the maximum distances were kept. The list of sidechain atoms can be seen in supporting table S1. The relative solvent accessibility of each amino acid was calculated with DSSP in BioPython 1.85.

### Neighbor Analysis

Spatial neighbors were assigned for each amino acid on the basis of the minimum distance between relevant side chain atoms (see supporting table S1) and relative solvent accessibility. With a 10% threshold for solvent accessibility, the surrounding residues were divided into 2 Å intervals based on their distance to the reference amino acid. The separation distance was taken as the shortest distance across all interatomic pairs formed between the two amino acids. The expected number of neighboring contacts, for each enzyme dataset, between amino acids *i* and *j* within a distance *d* and solvent-accessibility *ACC*, is given by [18]:

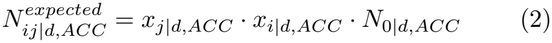

Here, *x*_*i*|*d,ACC*_ and *x*_*j*|*d,ACC*_ are the fractional abundances of amino acids *i* and *j* within the corresponding distance and solvent accessibility, and *N*_0|*d,ACC*_ is the total number of neighbor contacts. The enrichment of each pair relative to this expectation is expressed as a score function:

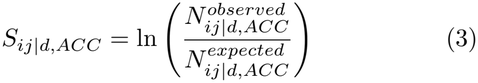

A positive score indicates a pair that is over-represented relative to random expectation, and a negative score indicates that a pair is under-represented compared to the expected distribution. The S_*ij*_ values in each dataset were symmetrically trimmed by discarding the lowest and highest 0.5%.

## Results & Discussion

### Solvent Accessibility of Active Site Amino Acids

The dataset curation of the serine hydrolases (EC 3.X.X.X), cutinases (EC 3.1.1.74), Low-activity PET-hydrolyzing enzymes, High-activity PET-hydrolyzing enzymes, and the all active PET-hydrolyzing enzyme groups resulted in 253, 15, 18, 21, 52 enzymes from PDB database and the PANDAS datasets, respectively. The clustered enzyme groups can be seen in the supporting tables S2, S3, and S4. Amino acids were clustered into the following five groups with respect to their physicochemical properties, which resulted in the following groups: aromatic (W, Y, F), branched aliphatic (V, L, I), aliphatic (A, P, M, C), weak polar (G, S, T), and polar (Q, N, H, K, R, D, G). Figure 1 shows the solvent accessibility within a 20 Å shell radius around the nucleophilic serine of all enzyme groups. The distribution of completely buried amino acids, found in the core, is relatively similar across all enzyme groups. As expected, the core is predominantly non-polar consisting of 6-8.5% aromatic, 31-34% branched aliphatic, and 23-30% aliphatic amino acids. Up to 25-30% of the amino acids in the core are weak polar. There seems to be a significant difference in the amount of charged amino acids in the core. The serine hydrolases have over twice the amount (9%) compared to low-activity PET-hydrolyzing enzymes (4%), cutinases (4%), and high-activity PET-hydrolyzing enzymes (3%).

**Figure 1.**
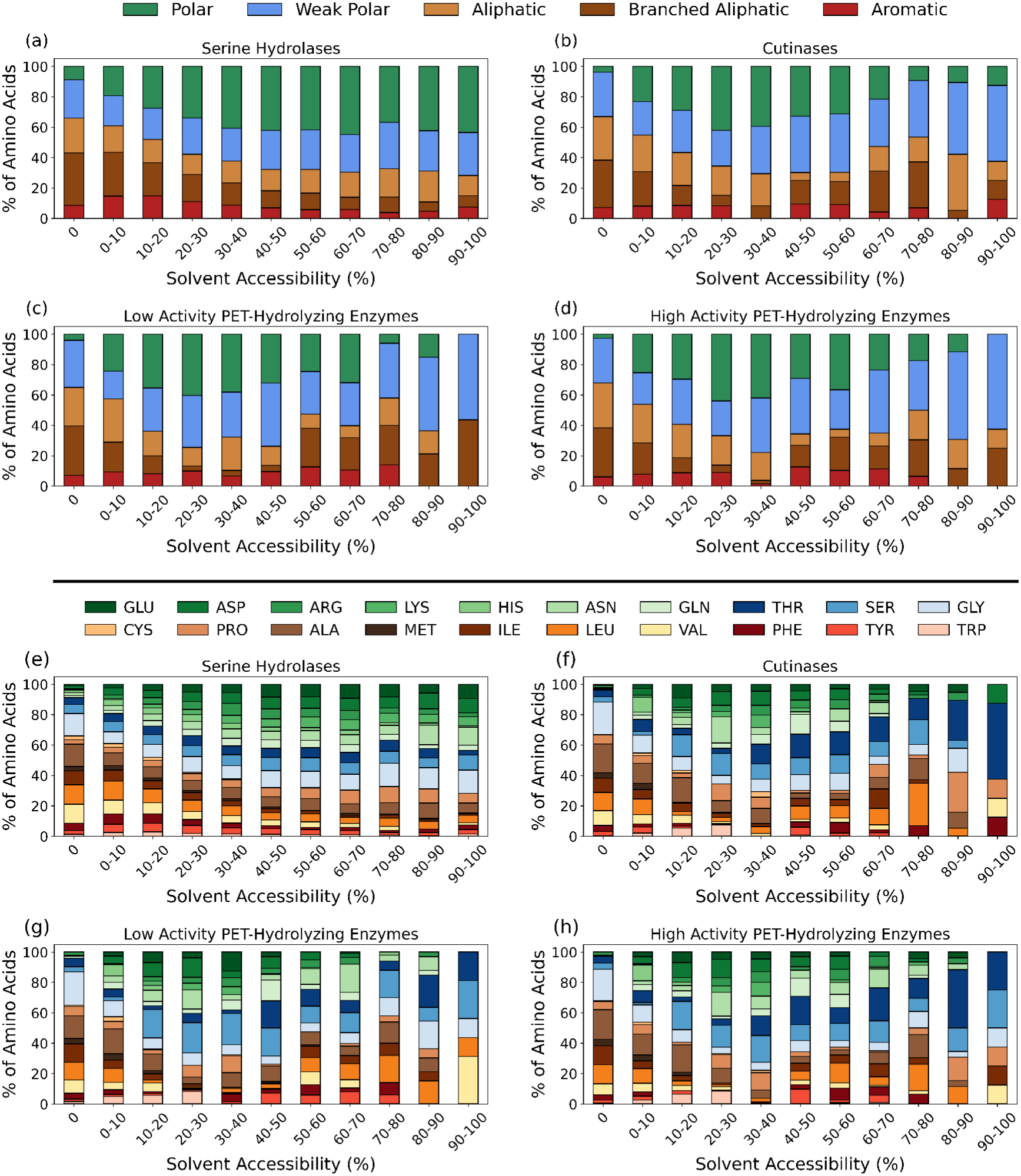
Amino acid frequency distribution with respect to solvent accessibility. (a)-(d) Shows the physicochemical grouped amino acid distribution, and (e)-(h) shows the individual amino acid distribution. (a) & (e) Serine Hydrolases (EC 3), (b) & (f) Cutinases (EC 3.1.1.74), (c) & (g) Low-activity PET hydrolyzing enzymes, (d) & (h) High-activity PET hydrolyzing enzymes

For the serine hydrolase group, moving from the protein interior to increasingly solvent exposed amino acids, a trend of branched aliphatic- and aliphatic amino acids decreasing while the proportion of polar amino acids is increasing as seen in figure 1a. This trend continues until a solvent accessibility of 50%. In the range above 50%, the fraction of weak polar and polar amino acids remains constant. In addition, the combined fraction of aromatic, aliphatic, and branched aliphatic amino acids remains constant above a solvent accessibility of 50%. Aliphatic amino acids occurs more frequently at increased solvent accessibility, while the fraction of aromatic- and branched aliphatic amino acids decrease. This is likely a result of a higher hydropathy of the branched aliphatic amino acids (according to Kyte-Dolittle [19]) where the three branched amino acids Isoleucine, Leucine, and Valine have the highest hydropathies. Interestingly, the pattern observed here is comparable with the findings from Petersen et al. [20], that investigated the solvent accessibilities of amino acids in 125 protein families.

The amino acid distribution in cutinases, above a 30% solvent accessibility as shown in figure 1b, is deviating from the distribution found in the serine hydrolase group (figure 2a). The fraction of branched aliphatic-, aliphatic-, and weak polar amino acids increases from 30% to 100% solvent accessibility, with a corresponding decrease in polar amino acids. Interestingly, the cutinase group exhibits a U-shaped distribution pattern across the four amino acid groups, excluding the aromatic amino acids. The absence of highly exposed polar amino acids and the increased presence of weak polar-, aliphatic-, and branched aliphatic amino acids groups is proposed to promote a favorable environment for the interaction with hydrophobic polymer substrates. Interestingly, the low- and high-activity PET hydrolyzing enzymes also display the same U-shaped amino acid distribution as observed in the cutinase group (figure 1c and 1d). This indicates that the molecular surfaces of these two enzyme groups are highly similar to that of cutinases. Sequence comparisons have revealed that cutinases are the closest homologs to PET-hydrolyzing enzymes and several characterized cutinases already display measurable activity towards PET [21, 22].

**Figure 2.**
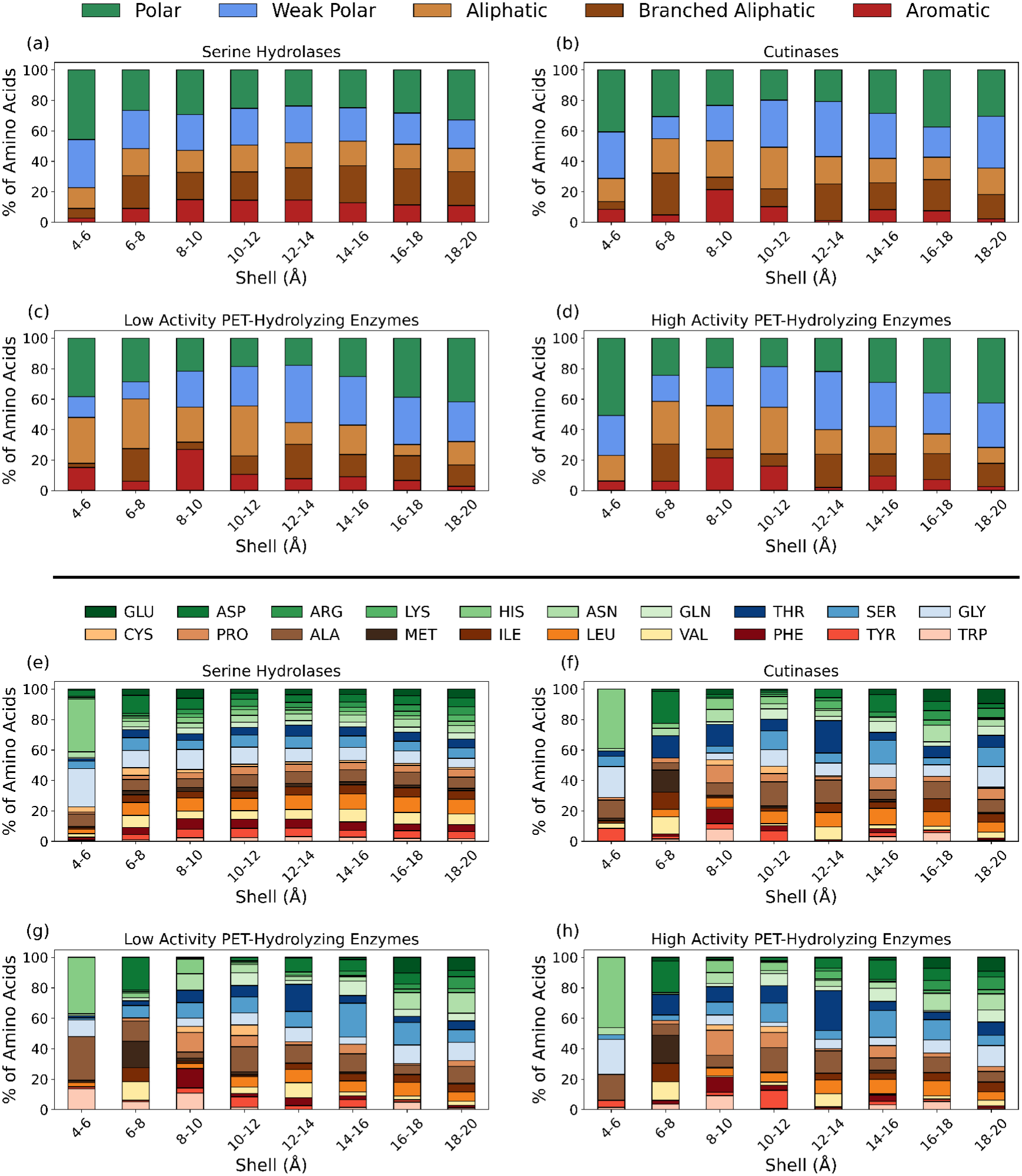
Amino acid frequency distribution with respect to distance from the nucleophilic serine. (a)-(d) Shows the physicochemical grouped amino acid distribution, and (e)-(h) shows the individual amino acid distribution. (a) & (e) Serine Hydrolases (EC 3), (b) & (f) Cutinases (EC 3.1.1.74), (c) & (g) Low-activity PET hydrolyzing enzymes, (d) & (h) High-activity PET hydrolyzing enzymes

The U-shaped solvent accessibility fingerprint of enzymes capable of hydrolyzing PET, namely low-, high activity PET-hydrolyzing enzymes, and cutinases hints towards coevolutionary pathway in these enzymes. Additionally, in both datasets there is no consistency in the UniProt [23] and RCSB PDB [24] EC number annotation. Some are referred to as PETases only (EC 3.1.1.101), others only carry the cutinase (EC 3.1.1.74), but the majority carry both. This inconsistent EC assignment across the dataset blurs the boundary of the dedicated PETase class compared to the cutinase class (see Supporting Table S4).

Examining the solvent accessibility frequency distribution of individual amino acids, it is evident that threonine is more prevalent at higher solvent accessibility levels for both cutinases and high-activity PET hydrolyzing enzymes than what is observed for the low-activity PET hydrolyzing enzymes and the serine hydrolases group as seen in figure 1e-h. Threonine is found more than 6-, and 8-fold more frequently in high-activity PET hydrolyzing enzymes than compared to serine hydrolases in the solvent accessibility levels of 80-90% and 90-100%, respectively (see supporting figure S5). In addition, high-activity PET hydrolyzing enzymes show a general trend of preferring highly exposed branched aliphatic amino acids with an enrichment of 5 to 13 times the frequency in serine hydrolases at solvent accessibilities above 50%.

In addition, threonine is found at a 5.5-fold higher frequency at 30-40% solvent accessibility and twice as often at 60-80% solvent accessibility in high-activity PET hydrolyzing enzymes than what is observed for low-activity PET hydrolyzing enzymes (see supporting figure S6). PET is a polymer which consists of both hydrophilic and hydrophobic moieties, where both threonine and branched aliphatic amino acids can interact favorably with the substrate without introducing substantial steric hindrances. Here branched aliphatic amino acids can interact through hydrophobic CH-CH interactions with the aliphatic ethylene moiety, as well as CH-π interactions with the delocalized π-system from the aromatic moiety of PET [25]. Threonine, whose methyl group allows for similar interactions, can also act as a hydrogen bond donor through its hydroxyl group to the PET polymer. Owing to its increased occurence and its hydrophobic- and hydrophilic character, the amino acid may play a crucial role in the initial binding and alignment of the substrate required for efficient hydrolysis.

### Spatial Distribution of Active Site Amino Acids

Apart from the solvent accessibility of active site amino acids, the spatial location of these amino acids around the active site is equally important for the enzyme-substrate interaction. The distribution of solvent exposed grouped amino acids (>0% solvent accessibility) in increasing concentric shells around the nucleophilic serine for the different enzyme groups is shown in figure 2a-d. The four enzyme groups exhibit a comparable frequency distribution of polar amino acids around the nucleophilic serine. The higher occurrence of polar amino acids adjacent to the nucleophilic serine, in the 4-6 and 6-8 Å shell, correspond primarily to the catalytic histidine and the catalytic aspartic/glutamic acid as seen in figure 2e-h.

The 4-6 Å shell has the highest occurrence of polar amino acids, whereas at 10-12 and 12-14 Å polar amino acids exhibits their lowest frequency, and an increase in frequency is observed at larger concentric shells. This trend produces an arch like feature of the polar and weak polar amino acids, whose curvature is larger for cutinase, low-, and high activity PET-hydrolyzing enzymes as compared to the serine hydrolase group. Due to the substantial reduction of polar amino acids in the 10-12 and 12-14 Å shell it is proposed to be an influential region for binding to hydrophobic surfaces.

The distribution of aliphatic- and branched aliphatic amino acids in cutinase, low-, and high-activity PET hydrolyzing enzymes differ from the distribution pattern observed in the serine hydrolase group. In the serine hydrolase group the distribution of these groups is constant in concentric shells above 8 Å, but it is irregularly distributed in the other three enzyme groups as seen in figure 2b-d. Interestingly, for the cutinase, low-, and high-activity PET hydrolyzing enzyme groups, the frequency of branched aliphatic amino acids in the 8-10 and 10-12 Å shell is significantly less than observed for the other shells apart from the 4-6 Å shell. In the same way these shells show a higher occurrence of aliphatic amino acids, this could be attributed to a reduced steric hindrance between the enzyme and the hydrophobic substrate surface, and therefore an enhanced enzymatic activity. Interestingly, the occurrence of aromatic amino acids is constant in the serine hydrolase group at distances further than 10 Å away from the nucleophilic serine, but irregularly spaced in the other three enzyme groups. In the other three enzyme groups this distribution shows a marked fluctuation for all of them. The highest occurrence is observed in the 8-10 Å shell as seen in figure 2b-d.

Low-activity PET hydrolyzing enzymes contain a considerably higher occurrence of aromatic amino acids in the 4-6 Å shell from the nucleophilic serine, as compared to the other three enzyme groups (figure 2a-d). In addition, the frequency of weak polar amino acids in the 4-6 Å shell is equivalent across all groups except for the low-activity PET hydrolyzing enzymes, where its occurrence is less than half than in the other enzyme groups. Upon expectation, it is apparent that alanine has most likely been substituted for glycine in both cutinases and high-activity PET hydrolyzing enzymes as seen in figure 2a and supporting figure S9. The majority of the aromatic amino acids observed in the 4-6 Å shell in the low activity PET-hydrolyzing enzyme group is tryptophan, whereas the composition of aromatic amino acids in cutinase and high activity PET-hydrolyzing enzymes are consisting mainly of tyrosine (figure 2f-h). In high-activity PET hydrolyzing enzymes a transition of bulky amino acids towards smaller aliphatic amino acids and a simultaneous increase of glycine adjacent to the nucleophilic serine is observed. This transition reduced steric hindrance, allows for easier access of bulky and aggregated substrate molecules into the active site. Mutagenesis experiments have shown the same trend, transforming low- to high-activity PET hydrolyzing enzymes [4, 26–29].

Interestingly, high-activity PET hydrolyzing enzymes have almost four times higher occurrence of threonine in the 6-8 A shell as compared to low-activity PET hydro lyzing enzymes, but is equivalent to that of cutinases (see supporting figure S9 and S10).

At larger distances from the nucleophilic serine, threonine occurs almost consistently 1.2 to 1.5 times more often in high-activity PET hydrolyzing enzymes compared to low activity PET hydrolyzing enzymes (see supporting figure S9. The higher occurrence of threonine across several distance cutoffs from the nucleophilic serine observed in cutinases and high-activity PET hydrolyzing enzymes addresses its potential significance in facilitating binding with hydrophobic surfaces, such as PET, for catalysis. Overall, the high-activity PET hydrolyzing enzyme group and the cutinases exhibits the highest similarity in the concentric shell amino acid distribution around the nucleophilic serine.

### Spatial Amino Acid Neighbor Analysis

The favored and disfavored pairwise interactions of amino acids plays an important for the overall physicochemical composition of the protein. This information provides a deeper insight into amino acid environments that support protein stability and serve a potential crucial role for protein functionality.

S_*ij*_ scores of selected amino acids (Serine, Threonine, and Phenylalanine) with solvent accessibilities above 10% of the serine hydrolases and all active PET hydrolyzing enzymes from PANDA are shown in figure 3. Contour plots, for the same solvent accessibility, of all amino acids are shown in figure S2 and S3. The distribution of enrichment scores, S_*ij*_, is shown in figure S4. For serine hydrolases, the neighboring environment of all serines in the 3 Å to 4 Å range shows a tendency in disfavoring the aromatic tryptophan and tyrosine amino acids, except for phenylalanine whose occurrence is similar to the expected values at all distances. In PET-hydrolyzing enzymes, serines are in generally observed to favor an environment consisting of tyrosine at a distance of 5 Å to 6 Å. At a distance of 3 Å to 4 Å tyrosines are however disfavored as neighbors. The occurrence of tryptophan is more frequent than expected at a 4 Å distance but is disfavored at distances between 5 Å to 6 Å. The apparent favoring of the serine-tryptophan pair at 4 Å is most likely the one pair occuring as part of the active site of this group. (figure 3b). The serine-tryptophan neighbor pair is not frequently found in serine hydrolases. However, if occuring they appear to be involved in an enzymatic functionality as seen. Also, the serine-tyrosine neighbor pair at a separation distance of 5 Å to 6 Å, occurs more frequently than expected in PET-hydrolyzing enzymes than in serine hydrolases. The lack of cysteine as an adjacent neighbor to serine might be explained by its strong nucleophilic nature to not compete with the catalytic serine.

**Figure 3.**
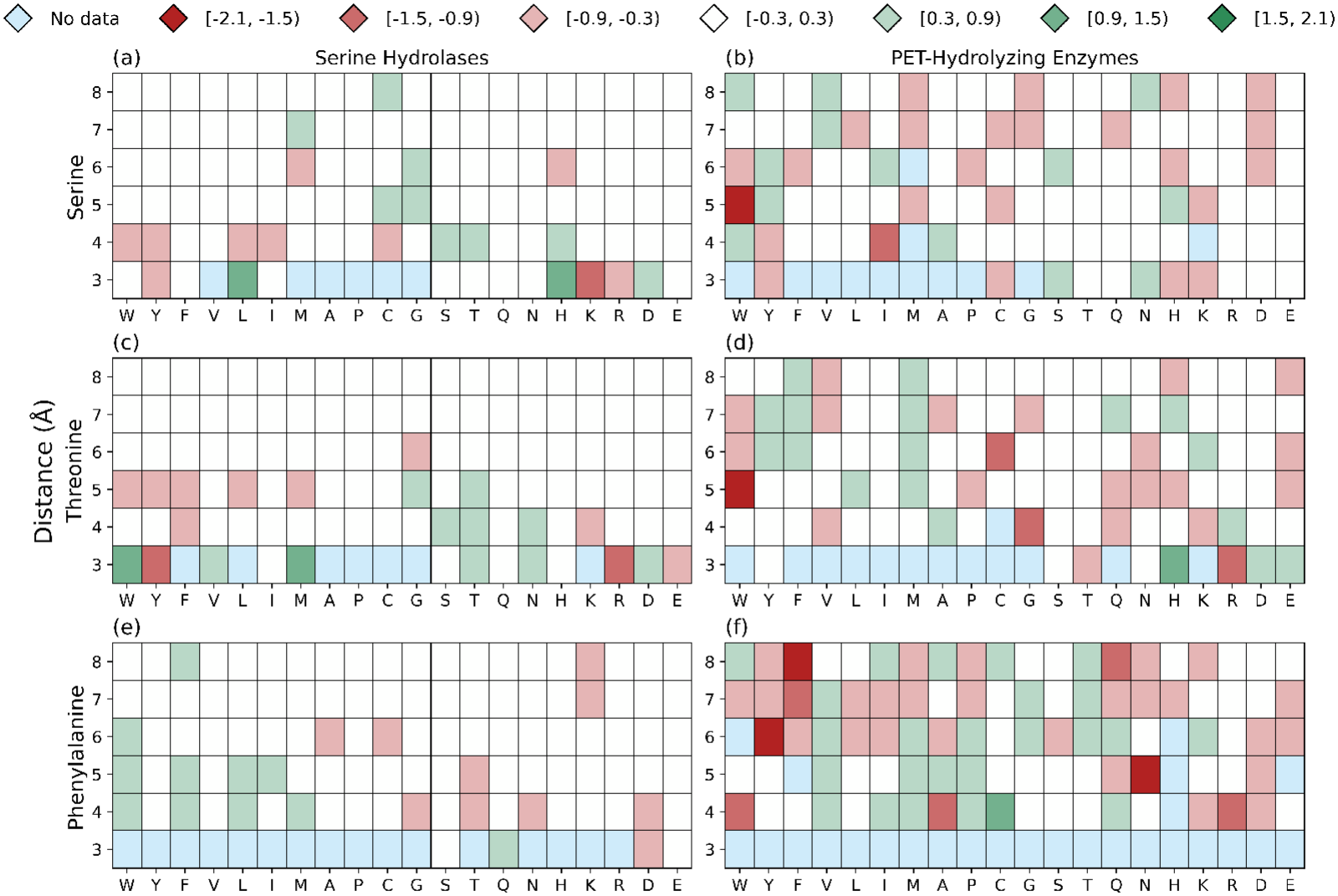
Heatmap of S_*ij*_ enrichment scores for neighboring amino acids of serine, threonine, and phenylalanine. Left column: Serine hydrolase and right column: PET-hydrolyzing enzymes. (a)-(b) Serine, (c)-(d) Threonine, and (e)-(f) Phenylalanine. Amino acids with a solvent accessibility of less than 10% are excluded.

Surprisingly, the threonine-tryptophan pair is found to be overrepresented at 3 Å and 7 Å separation distances in the serine hydrolase enzyme group. In contrast, for PET-hydrolyzing enzymes the same trend is not observed, where it is disfavored at 5 Å to 7 Å distances (figure 3c and 3d).

Threonine-threonine neighbor pairs at 3 Å to 6 Å separation distances are overrepresented in serine hydrolases. In PET-hydrolyzing enzymes, it is however slightly underrepresented at a 3 Å separation distance while otherwise showing the expected distribution in the shown 4 Å to 8 Å distance range. When considering the increased occurrence of threonine in especially cutinases and high-activity PETases in figure 2, it indicates that threonine is more evenly distributed in PET-hydrolyzing enzymes. By increasing the distance between these amino acids a larger surface area can be covered, and can facilitate better binding to a PET surface.

The two cationic amino acids, lysine and arginine, are underrepresented as adjacent neighbors (3 Å to 4 Å) to threonine in serine hydrolases. The same is observed for PET-hydrolyzing enzymes, but with arginine being favored at 4 Å and lysine at a distance of 6 Å. The preference for positively charged amino acids as neighbors to threonine can arise from the synergy between the CH-CH and CH-π interactions from threonine and cation-π interactions with the aromatic moiety of the PET surface [25].

In the serine hydrolase enzyme group, phenylalanine shows a clear preference for other aromatic and hydrophobic amino acids, while polar and charged amino acid neighbors are generally underrepresented, as seen in figure 3d. This trend is also observed for the two other aromatic amino acids in figure S2a and S2. The environment surrounding phenylalanine in PET-hydrolyzing enzymes does not exhibit the same preference for aromatic rings and under representation of polar and charged amino acids.

In serine hydrolases, amino acids with similar physico chemical characteristics are preferred as neighbors (see supporting figure S2). The neighboring environment land scape in PET-hydrolyzing enzymes appears to be more complex than observed for the serine hydrolase enzyme group (figure 3f). Here the aromatic amino acids as neigh bors to phenylalanine are mostly disfavored, with an exceptions of the phenylalanine-tryptophan neighbor pair being preferred at 8 Å. The general preference has shifted from aromatic amino acid neighbors to aliphatic, branched aliphatic, and polar amino acids, with preferences for valine, methionine, and proline at a broad range of distances. The observed under representation of the charged amino acid group however still holds, with the exception of lysine at a separation distance of 6 Å. The preference shift of phenylalanine from a π-π stacking to CH-π interaction may be explained by the increased affinity towards the aromatic moiety of the PET substrate.

## Conclusion

The analysis of amino acids as a function of solvent accessibility and spatial distance from the nucleophilic serine has shown that cutinases and PET-hydrolyzing enzymes were found to share the same U-shaped fingerprint of polar, weak polar, aliphatic, branched aliphatic, and aromatic amino acids. Additionally, threonine was found to play an important role in the protein substrate interaction for PET-hydrolyzing enzymes compared to serine hydrolases. Across the different annotated datasets for PETases, cutinases, and serine hydrolases, the spatial amino acid distribution analysis suggests that PETases, as a subgroup of serine hydrolases, should rather be considered as cutinases with PET-hydrolyzing activity instead.

## Abbreviations

(PET): polyethylene terephthalate
(EC): Enzyme Commission

## Data Availability

The data underlying this article will be shared on reasonable request to the corresponding author.

## Author contributions statement

**Jacob Koch**: Investigation; conceptualization; visualization; formal analysis; writing, review, and editing. **Evamaria I. Petersen**: Supervision; conceptualization, and review. **Peter Fojan**: Supervision; conceptualization, and review.

