## Supporting Information for "Do Natural PETases Exist: A Spatial Investigation of Amino Acids in Natural PET-Hydrolyzing Enzymes"

### Do Natural PETases Exist: A Structural Investigation of the Amino Acid Composition of PET Hydrolyzing Enzymes


| Amino Acid | Atoms |
| --- | --- |
| ALA | CB |
| ARG | NE, CZ, NH1, NH2 |
| ASN | CG, OD1, ND2 |
| ASP | CG, OD1, OD2 |
| CYS | CB, SG |
| GLN | CD, OE1, NE2 |
| GLU | CD, OE1, OE2 |
| GLY | CA |
| HIS | CG, ND1, CD2, CE1, NE2 |
| ILE | CB, CG1, CG2, CD1 |
| LEU | CG, CD1, CD2 |
| LYS | CE, NZ |
| MET | CG, SD, CE |
| PHE | CG, CD1, CD2, CE1, CE2, CZ |
| PRO | CB, CG, CD |
| SER | CB, OG |
| THR | CB, OG1, CG2 |
| TRP | CG, CD1, CD2, NE1, CE2, CE3, CZ2, CZ3, CH2 |
| TYR | CG, CD1, CD2, CE1, CE2, CZ, OH |
| VAL | CB, CG1, CG2 |

**Table S1** List of relevant sidechain atoms.

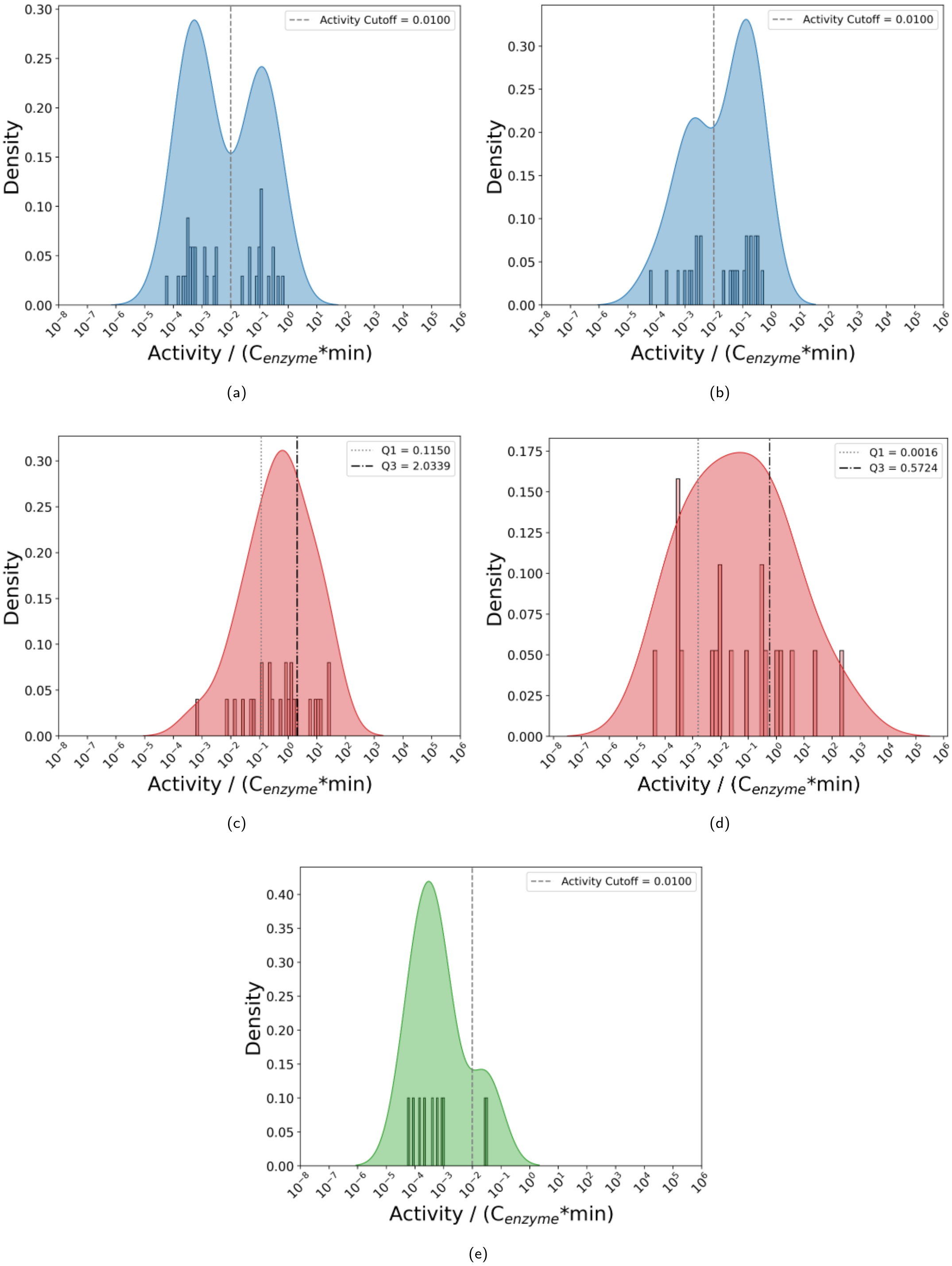


**Figure S1** Histograms and kernel density estimation (KDE) plots. (a) PET film degradation measured by $\mathrm{mg/L}$ aromatic products, (b) PET powder degradation measured by $\mathrm{mg/L}$ aromatic products, (c) PET powder degradation measured by $\mu\mathrm{g}$ aromatic products, (d) PET film degradation measured by $\mathrm{M}$ aromatic products, (e) PET powder degradation measured by $\mu\mathrm{M}$ aromatic products.

| PDB ID |
| --- |
| 10EQ 1EVQ 1MPX 1UTJ 29HB 2VPT 3HI0 3QFH 4AW7 4HVT 4UBJ 5ILB 6JTU 7OZM 8UW8 13XL 1F1Z |
| 1MT3 1UXO 2AR9 2WAA 3HLK 3QO6 4BE4 4HXE 4UHC 5J72 6NKD 7RAG 8VPM 1A5H 1F9D 1MWT |
| 1VE6 2BKL 2WJD 3I6Y 3RM3 4BIN 4I0W 4X90 5SYM 6NOB 7VYZ 8WZL 1A7A 1FI8 1N1M 1VKH 2CZQ |
| 2WYI 3IT5 3SYJ 4BKX 4IW4 4Y01 5THM 6OFS 7WNU 8XX9 1AC5 1FN8 1O5E 1WKY 2D43 2XLC 3JD53 |
| 3T52 4C01 4JHL 4ZWN 5TXC 6QE2 7Y7O 8YK2 1AH7 1FUJ 1OT5 1WME 2DQ6 2XUA 3K6Y 3T8I 4C87 |
| 4L7Q 5A0S 5X6S 6RMG 8C2O 9AZG 1AU8 1GVL 1P3C 1WPX 2EAE 2YIJ 3KQZ 3TMP 4CCE 4L8F |
| 5ANB1 5X7P 6S04 8E7F 9BD4 1AUO 1HYL 1PP4 1WVM 2F9N 2Z9I 3KVN 3U0V 4CCY 4LXG 5AOB 5Y09 |
| 6UGK 8HU6 9C0N 1BF6 1ISG 1Q0Z 1XT9 2FOM 3AKF 3LPD 3UUE 4CIA 4M6G 5C2Z 6AAE 6UQX 8I0A |
| 9DQL 1BOQ 1IVN 1QBB 1Y4W 2FP3 3B5Q 3LXU 3WA7 4DGJ 4MZD 5CH8 6D3F 6V7N 8IY8 9EKQ |
| 1BRU 1JJI 1QGI 1Y7H 2H1I 3DFJ 3MIL 3WMT 4E11 4NFU 5DWA 6DDT 6VST 8JH8 9FCR 1BS9 1KCF |
| 1QTR 1Y7V 2LT5 3DOH 3N2Z 3WOJ 4F9V 4NMW 5E4Y 6EHN 6W8R 8K9Q 9FEH 1BWR 1KXA 1QY6 |
| 1YCD 2O7R 3F98 3NDY 3WY2 4FTW 4NS4 5EGN 6EOO 7EQX 8P2M 9FYL 1C7J 1L7R 1RYP 1YM0 |
| 2OKX 3FAN 3OQC 3WY8 4FVB 4PSU 5FFN 6G21 7FE3 8PVS 9J07 1CT0 1LL7 1TZP 1Z8W 2OLG 3FLA |
| 3P2M 3WYD 4G3H 4RNC 5FRD 6GUP 7K4O 8QD4 9P1D 1DXP 1LNS 1UKC 1ZI6 2OQ5 3H09 3PE6 |
| 3WZL 4GPG 4ROT 5H3B 6HFZ 7MI6 8SVF 1E5T 1MBQ 1USW 1ZRS 2VL4 3H2K 3PIE 4A57 4HU8 4RYD |
| 5HK8 6IRU 7NN3 8TRF |

**Table S2** List of the enzymes in the serine hydrolase enzyme group (EC 3) without cutinases, lipases, and PETases (EC 3.1.1.74, EC 3.1.1.3, and EC 3.1.1.101) clustered with MMSeqs2 at 30% sequence identity and 80% sequence coverage.

| PDB ID |
| --- |
| 3DEA 3VIS 5AJH 7CEF 7QJT 8JCT 9HYD 3QPC 4OYL |
| 5LUI 7CY3 7W45 8YTU 9J8I 3QPD 4PSE 5X88 7QJO |
| 7YKP 9EWR |

**Table S3** List of the enzymes in the cutinase enzyme group (EC 3.1.1.74) clustered with MMSeqs2 at 95% sequence identity and 80% sequence coverage.

| PDB / Identifier | Enzyme Dataset | UniProtKB EC Number | PDB EC Number |
|---|---|---|---|
| 7EOA | HA | N/A | 3.1.1.74 / 3.1.1.101 |
| 6EQE | HA | 3.1.1.101 | 3.1.1.101 |
| 1CEX | HA | 3.1.1.74 | 3.1.1.74 |
| 7QJT | HA | 3.1.1.74 / 3.1.1.101 | 3.1.1.74 / 3.1.1.101 |
| 7YKP | HA | 3.1.1.74 / 3.1.1.101 | 3.1.1.3 / 3.1.1.74 / 3.1.1.101 |
| 4EB0 | HA | 3.1.1.74 / 3.1.1.101 | 3.1.1.74 / 3.1.1.101 |
| 3VIS | HA | 3.1.1.74 / 3.1.1.101 | 3.1.1.74 / 3.1.1.101 |
| 4OYY | HA | 3.1.1.74 | 3.1.1.74 |
| 5LUI | HA | 3.1.1.74 / 3.1.1.101 | 3.1.1.74 / 3.1.1.101 |
| 7QJP | HA | N/A | N/A |
| UPI00078146B5 | HA | N/A | N/A |
| E9UPM2 | HA | 3.1.1.3 | N/A |
| E8U721 | HA | 3.1.1.3 | N/A |
| P19833 | HA | N/A | N/A |
| UPI000E3D592A | HA | N/A | N/A |
| D4Q9N1 | HA | 3.1.1.74 / 3.1.1.101 | N/A |
| 716 [1] | HA | N/A | N/A |
| TaC [2] | HA | N/A | N/A |
| 7QJO | LA | 3.1.1.74 / 3.1.1.101 | 3.1.1.74 / 3.1.1.101 |
| 5AJH | LA | 3.1.1.74 | 3.1.1.74 |
| 7DZT | LA | 3.1.1.101 | 3.1.1.101 |
| 8AIS | LA | N/A | N/A |
| QDI72884.1 | LA | N/A | N/A |
| WP_034624255.1 | LA | N/A | N/A |
| UPI0005FA037A | LA | N/A | N/A |
| UPI0008E72BEE | LA | N/A | N/A |
| A0A2K9LIT3 | LA | N/A | N/A |
| UPI00086A1D61 | LA | N/A | N/A |
| A0A0N0MY27 | LA | N/A | N/A |
| A0A3L8BW54 | LA | N/A | N/A |
| WP_034624255.1 | LA | N/A | N/A |
| BAB86909.1 | LA | N/A | N/A |
| WP_085749238.1 | LA | N/A | N/A |
| A0A0G3BI90 | LA | N/A | N/A |
| E9LVH7 | LA | 3.1.1.74 / 3.1.1.101 | N/A |
| D1A2H1 | LA | 3.1.1.74 / 3.1.1.101 | N/A |
| A0A3L8BDT3 | LA | N/A | N/A |

**Table S4** EC numbers from RCSB PDB and UniProt of the high-activity (HA) and low-activity (LA) PET-hydrolyzing enzyme groups, clustered with MMSeqs2 at 95% sequence identity and 80% sequence coverage.

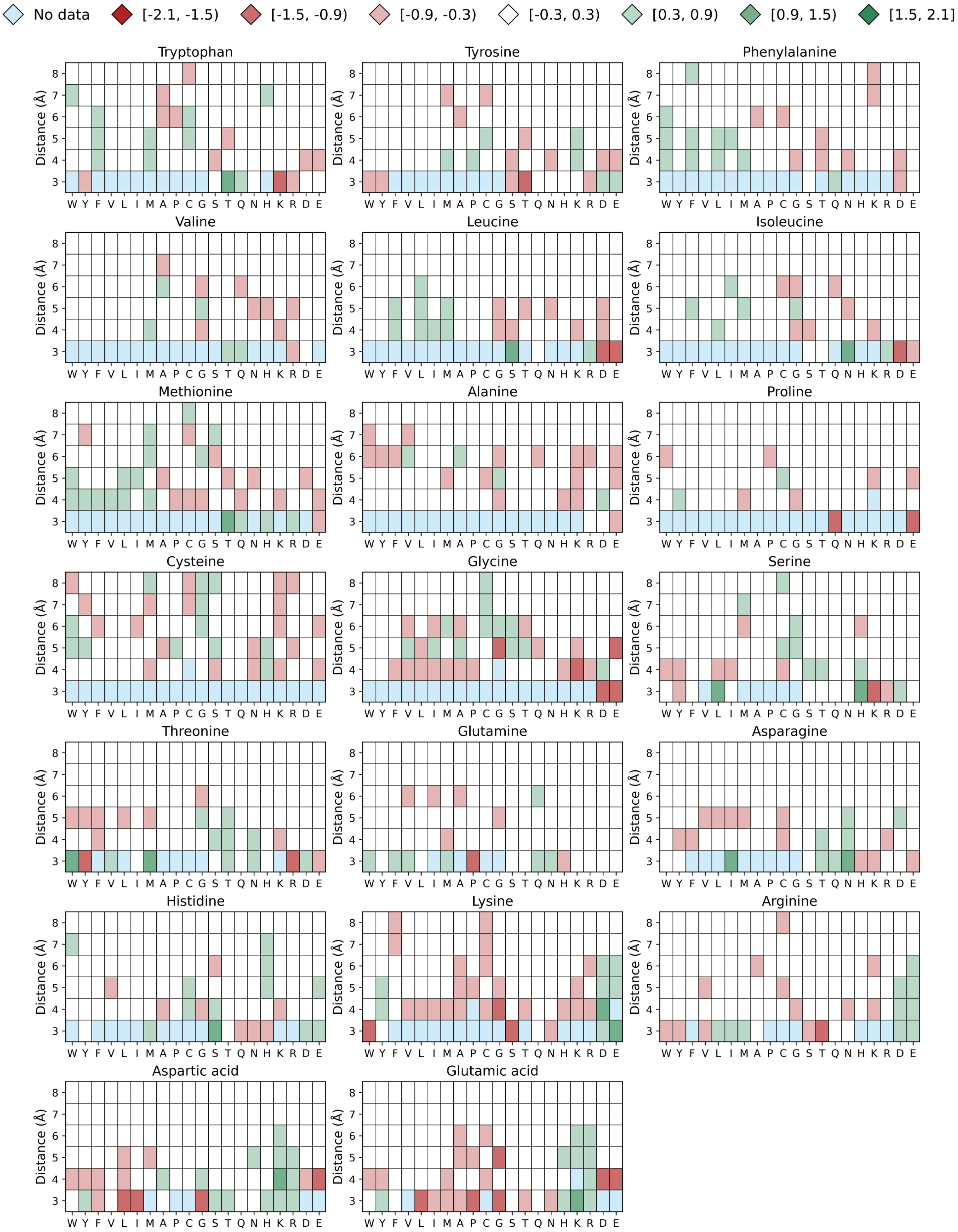


**Figure S2** Heatmap of $S_{ij}$ enrichment scores for neighboring amino acids for the serine hydrolase group. Amino acids with a solvent accessibility of less than 10% are excluded.

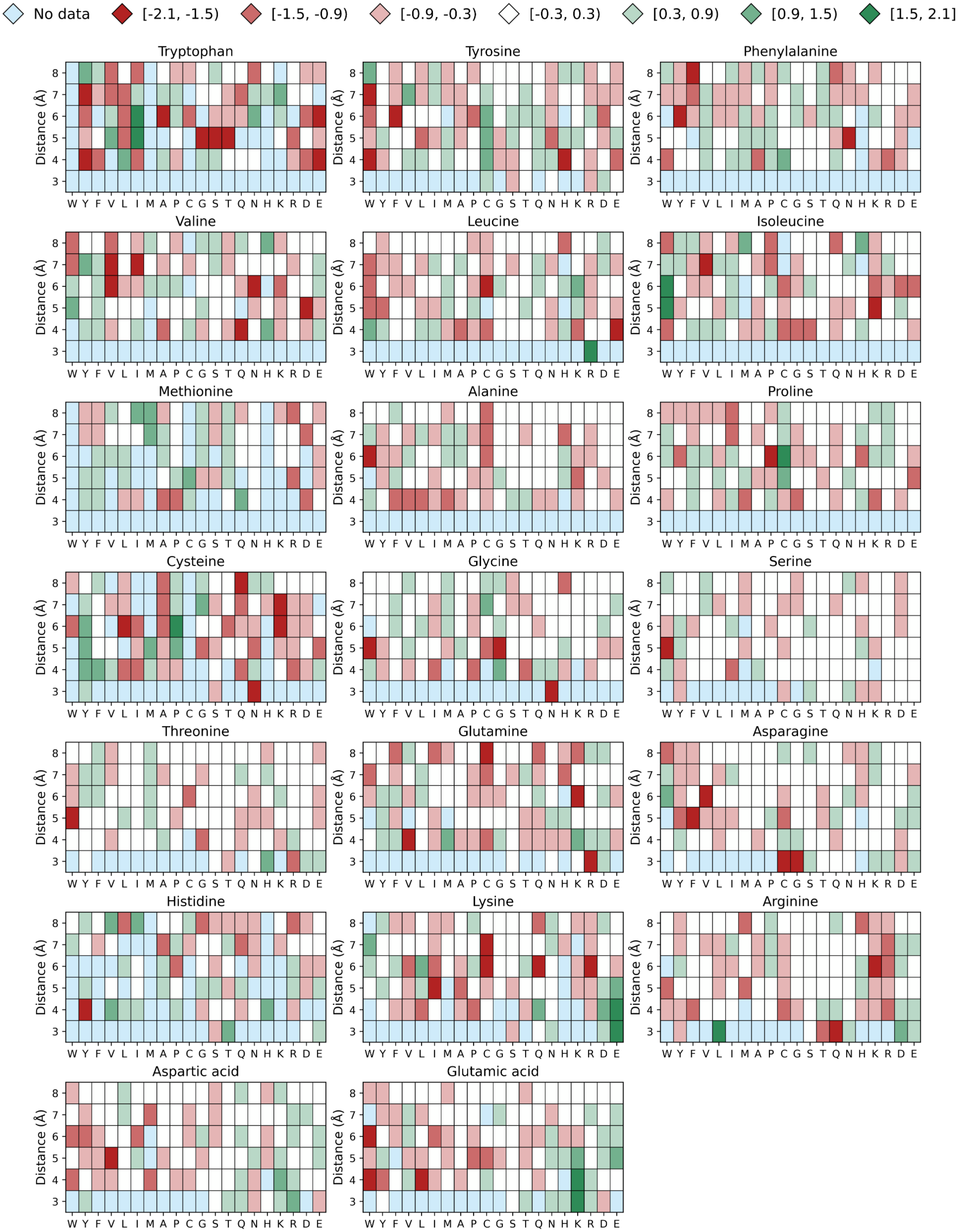


**Figure S3** Heatmap of $S_{ij}$ enrichment scores for neighboring amino acids for the all active PET-hydrolyzing group. Amino acids with a solvent accessibility of less than 10% are excluded.

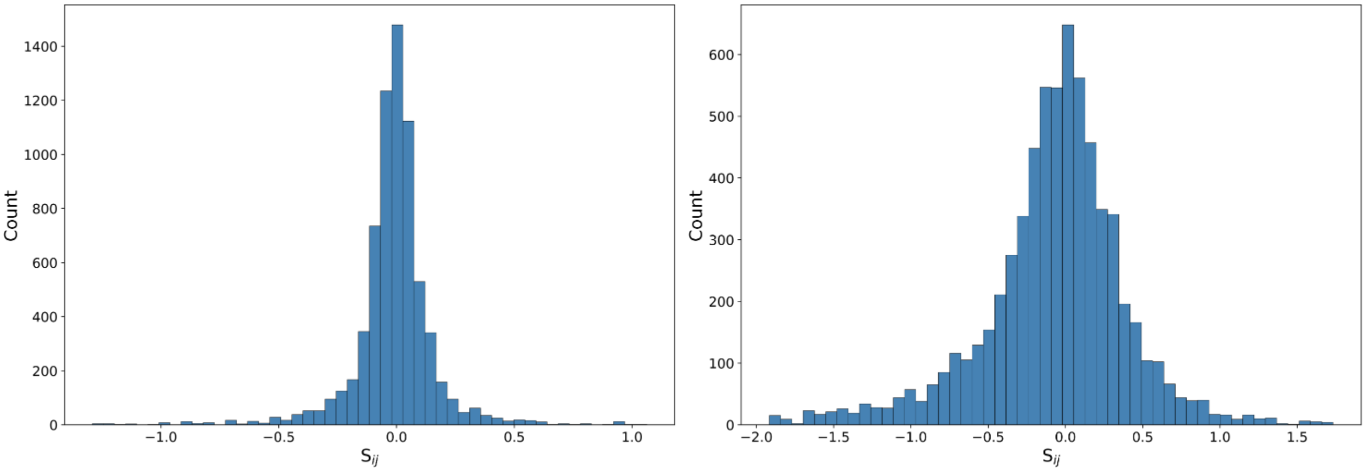


(a) (b)

**Figure S4** Distributions of $S_{ij}$ values for the (a) Serine hydrolase and (b) all active PANDAS enzyme datasets, trimmed to the 0.5th-99.5th percentile range.

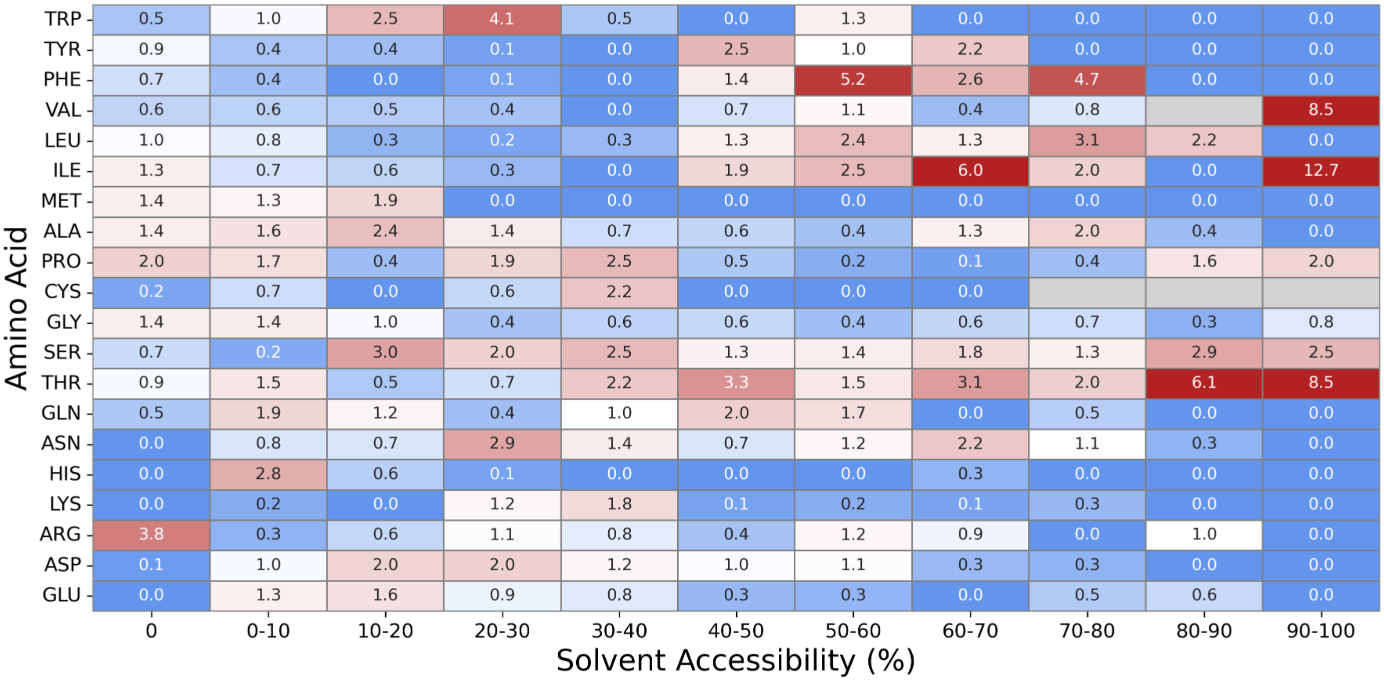


**Figure S5** Relative enrichment of each amino acid within solvent accessibility levels of high activity PET hydrolyzing enzymes with respect to serine hydrolases.

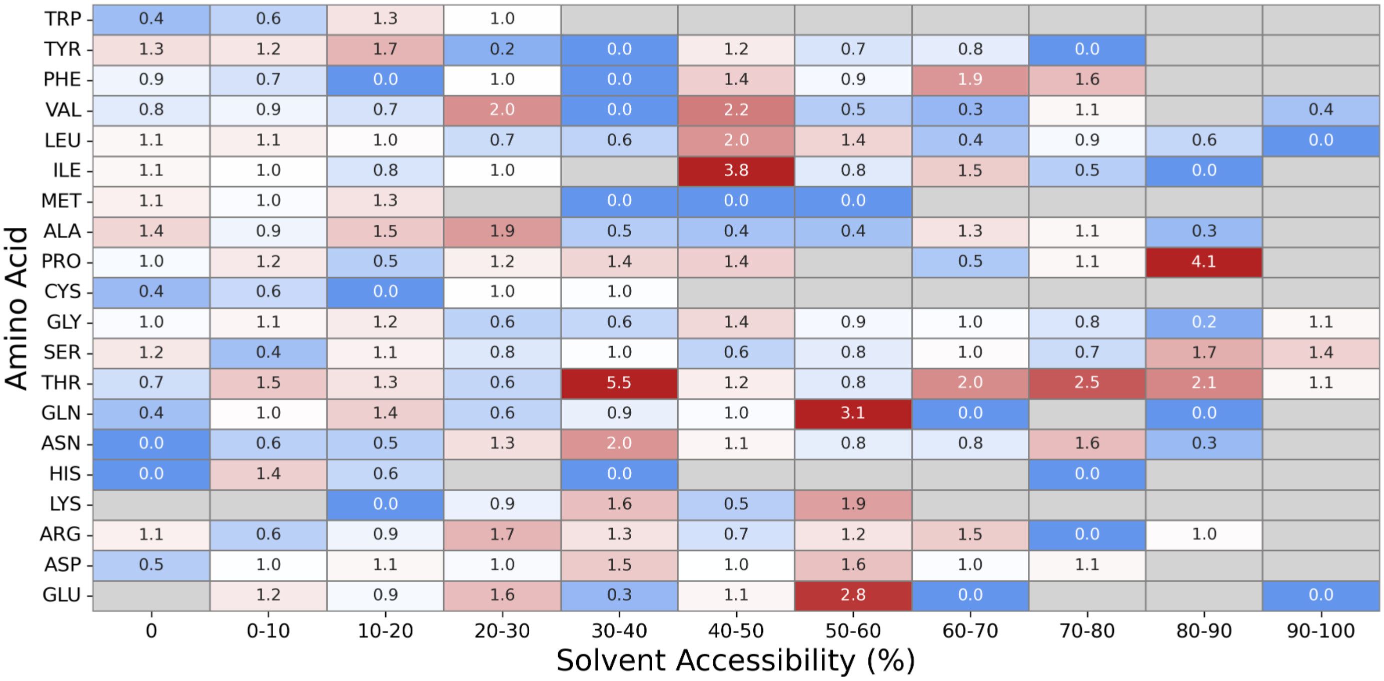


**Figure S6** Relative enrichment of each amino acid within solvent accessibility levels of high-activity PET hydrolyzing enzymes with respect to low-activity PET hydrolyzing enzymes. Gray indicates that no amino acid occurs at that solvent accessibility in the former dataset.

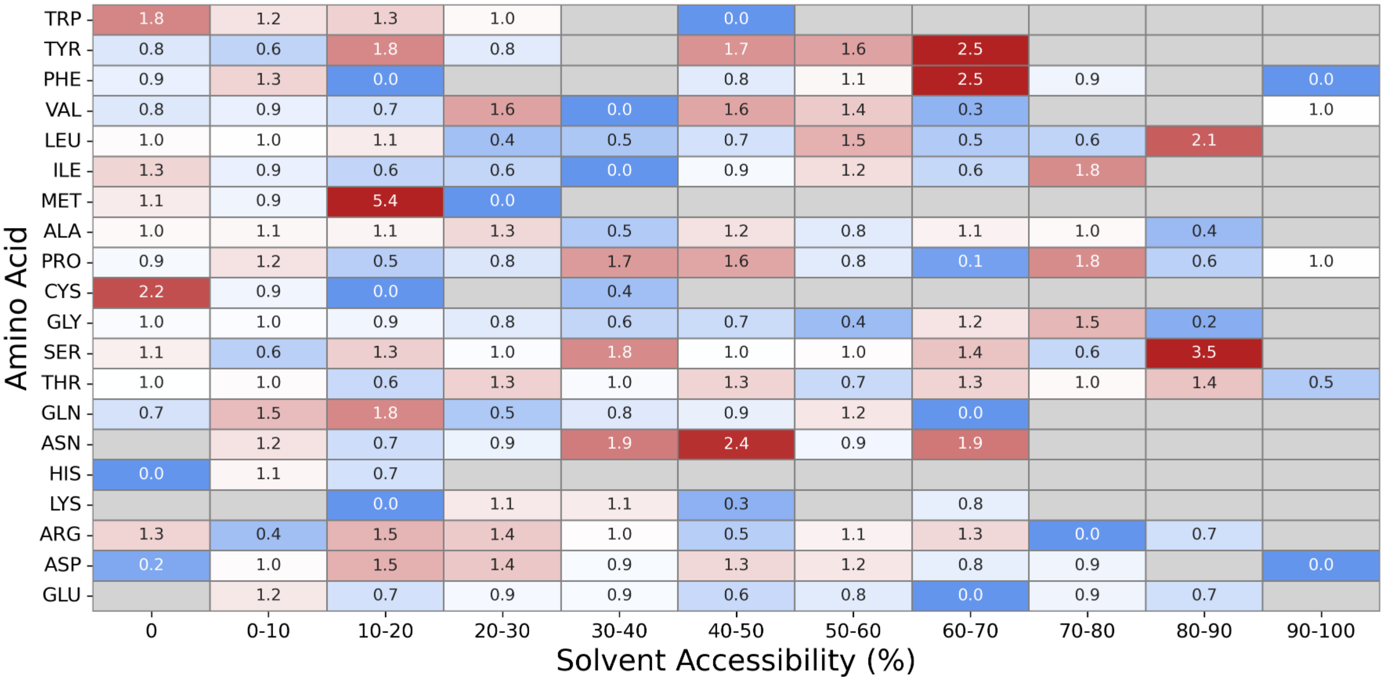


**Figure S7** Relative enrichment of each amino acid within solvent accessibility levels of high-activity PET hydrolyzing enzymes with respect to cutinases. Gray indicates that no amino acid occurs at that solvent accessibility in the former dataset.

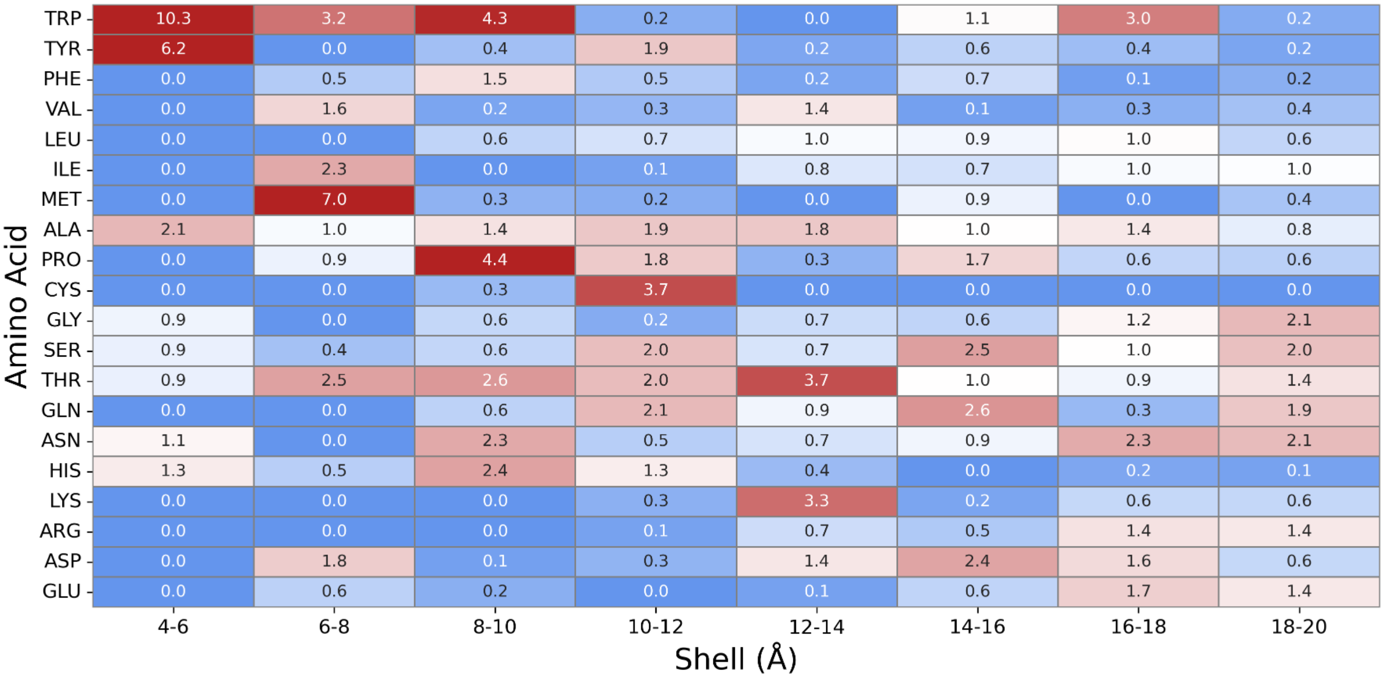


**Figure S8** Relative enrichment of each amino acid within shells of high-activity PET hydrolyzing enzymes with respect to serine hydrolases.

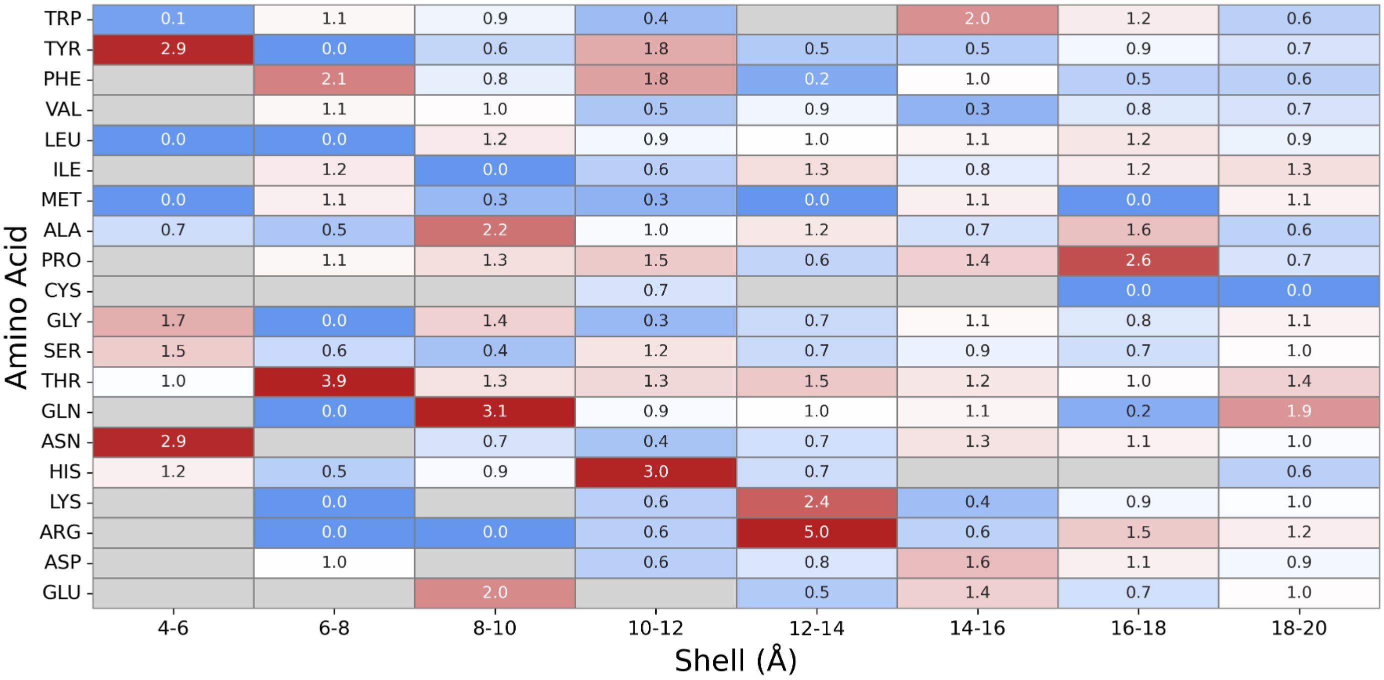


**Figure S9** Relative enrichment of each amino acid within shells of high-activity PET hydrolyzing enzymes with respect to low-activity PET hydrolyzing enzymes. Gray indicates that no amino acid occurs at that solvent accessibility in the former dataset.

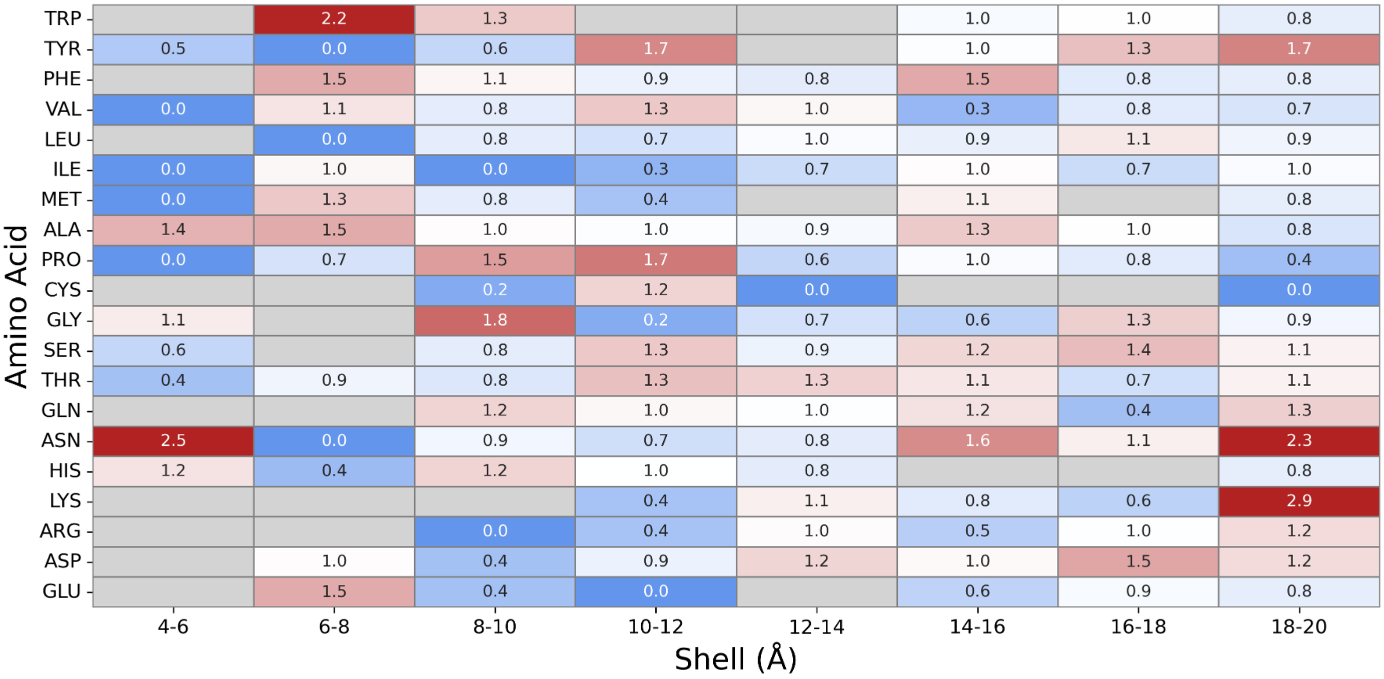


**Figure S10** Relative enrichment of each amino acid within solvent accessibility levels of high-activity PET hydrolyzing enzymes with respect to cutinases. Gray indicates that no amino acid occurs at that solvent accessibility in the former dataset.
